# OIP5-AS1 Promotes Malignant Progression and Cisplatin Resistance in Oral Squamous Cell Carcinoma Through miR-128-3p-Dependent Ferroptosis Suppression

**DOI:** 10.64898/2026.12.15.774236

**Authors:** Hongyan Gao, Jijun Chen, Yuyuan Shi, Keda Fang, Danhua Ma, Jiayan Fan, Xinyu Xia, Haokun Chen, Liang Wang

## Abstract

Oral squamous cell carcinoma (OSCC) is a highly aggressive malignancy characterized by poor prognosis and frequent resistance to cisplatin-based chemotherapy. Ferroptosis, an iron-dependent form of regulated cell death, has emerged as a critical mechanism in tumor progression and therapeutic response. However, the regulatory network linking non-coding RNAs to ferroptosis in OSCC remains largely undefined. In this study, we investigated the role of the long non-coding RNA OIP5-AS1 in OSCC progression and cisplatin resistance, focusing on its regulation of miR-128-3p-mediated ferroptosis. OIP5-AS1 expression was significantly upregulated in OSCC tissues, cell lines, and cisplatin-resistant CAL-27/DDP cells, whereas miR-128-3p expression was markedly downregulated. Functional assays demonstrated that OIP5-AS1 promoted proliferation, migration, invasion, and epithelial–mesenchymal transition while inhibiting apoptosis and ferroptosis in OSCC cells. Mechanistically, OIP5-AS1 acted as a competing endogenous RNA to sponge miR-128-3p, thereby relieving repression of its downstream target SLC7A11/xCT. This led to activation of the SLC7A11/xCT–GPX4 axis, suppression of lipid peroxidation, and reduced intracellular ROS and Fe²⁺ accumulation. Restoration of miR-128-3p reversed OIP5-AS1-induced ferroptosis resistance and attenuated malignant phenotypes both *in vitro* and *in vivo*. Moreover, miR-128-3p overexpression re-sensitized cisplatin-resistant OSCC cells by promoting ferroptotic cell death. Collectively, our findings identify a novel OIP5-AS1/miR-128-3p/SLC7A11 regulatory axis that drives ferroptosis evasion and cisplatin resistance in OSCC, highlighting a potential therapeutic target for improving treatment outcomes.

## 1. Introduction

Oral squamous cell carcinoma (OSCC) is the predominant histological subtype of oral malignancy and remains a major global health burden[1]. According to GLOBOCAN 2022, cancers of the lip and oral cavity accounted for approximately 389,846 new cases and 188,438 deaths worldwide, ranking among the leading cancer types in both incidence and mortality[2]. OSCC is characterized by aggressive local invasion, cervical lymph-node metastasis, postoperative recurrence, and substantial functional impairment of speech, swallowing, and quality of life[1]. Although surgery combined with radiotherapy and platinum-based chemotherapy has improved local disease control, the prognosis of patients with advanced or recurrent OSCC remains unsatisfactory[3]. Intrinsic or acquired resistance to cisplatin continues to limit therapeutic efficacy and represents a major obstacle to durable disease control. Therefore, defining the molecular mechanisms that drive OSCC progression and chemoresistance is essential for developing more effective therapeutic strategies[4].

Ferroptosis is a non-apoptotic form of regulated cell death driven by iron-dependent lipid peroxidation. Unlike apoptosis, necroptosis, or autophagy, ferroptosis is biochemically characterized by excessive accumulation of lipid reactive oxygen species, depletion of intracellular antioxidant capacity, disruption of iron homeostasis, and mitochondrial morphological alterations, including mitochondrial shrinkage, membrane condensation, and reduced cristae[5]. The SLC7A11/xCT-GSH-GPX4 pathway is one of the central defense systems against ferroptosis. SLC7A11/xCT mediates cystine uptake through system Xc−, thereby maintaining glutathione synthesis[6], while glutathione peroxidase 4 (GPX4) detoxifies lipid hydroperoxides and prevents lethal membrane lipid peroxidation[7]. Conversely, dysregulation of iron-handling proteins such as transferrin receptor 1 (TFRC) can alter intracellular labile iron pools and ferroptotic vulnerability[8]. Recent evidence indicates that ferroptosis is closely involved in OSCC biology and that activating ferroptosis may suppress tumor growth and overcome cisplatin resistance[9–11]. These findings suggest that ferroptosis evasion may be an important mechanism underlying OSCC progression and chemoresistance.

Long non-coding RNAs (lncRNAs) have emerged as critical regulators of cancer initiation, progression, metastasis, and therapeutic response[12]. Through interactions with microRNAs, RNA-binding proteins, chromatin-modifying complexes, and mRNA transcripts, lncRNAs can reshape oncogenic signaling networks at transcriptional and post-transcriptional levels[13]. Increasing evidence further indicates that lncRNAs participate in ferroptosis regulation by modulating iron metabolism, lipid peroxidation, antioxidant defense systems, and the SLC7A11-GPX4 axis. OIP5-AS1, also known as Cyrano, is a conserved lncRNA that has been implicated in multiple malignant tumors[14, 15]. It has been reported to regulate cancer cell proliferation, apoptosis, invasion, epithelial–mesenchymal transition, and drug resistance, frequently through competing endogenous RNA mechanisms. In OSCC, OIP5-AS1 has been associated with cisplatin resistance through the miR-27b-3p/TRIM14 axis, and recent expression-profile evidence also supports its potential relevance across different OSCC stages[16]. However, whether OIP5-AS1 promotes OSCC progression and cisplatin resistance by regulating ferroptosis has not been clarified.

miR-128-3p is widely recognized as a tumor-suppressive microRNA in several types[17]. In OSCC-related models, miR-128 family members have been shown to inhibit proliferation, migration, invasion, and epithelial–mesenchymal transition while promoting apoptosis[18]. More recent evidence in tongue squamous cell carcinoma suggests that miR-128-3p may also enhance chemosensitivity by targeting oncogenic signaling pathways[19]. Importantly, miR-128-3p has been linked to ferroptosis regulation through SLC7A11 in other tumor contexts. For example, OIP5-AS1 was reported to inhibit ferroptosis in prostate cancer by regulating the miR-128-3p/SLC7A11 signaling pathway[20], providing a mechanistic precedent for an OIP5-AS1–miR-128-3p–SLC7A11 regulatory network. Nevertheless, the role of miR-128-3p-mediated ferroptosis in OSCC, particularly in relation to OIP5-AS1 and cisplatin resistance, remains unknown.

In our preliminary analyses, OIP5-AS1 was markedly upregulated in OSCC tissues and OSCC cells, whereas miR-128-3p was significantly downregulated. Bioinformatic prediction and OIP5-AS1 gain- and loss-of-function experiments further suggested a negative regulatory relationship between OIP5-AS1 and miR-128-3p, while target prediction identified SLC7A11 as a potential downstream target of miR-128-3p. Based on these observations, we hypothesized that OIP5-AS1 promotes OSCC progression and cisplatin resistance by suppressing miR-128-3p-dependent ferroptosis through the SLC7A11/xCT-GPX4 axis. To test this hypothesis, we investigated OIP5-AS1 expression and function in OSCC tissues, OSCC cell lines, cisplatin-resistant CAL-27/DDP cells, and xenograft models. We further examined the effects of OIP5-AS1 and miR-128-3p on malignant phenotypes, ferroptosis-related markers, intracellular ROS, MDA, GSH, Fe²⁺ levels, mitochondrial morphology, and cisplatin sensitivity. Our study aims to define a previously unrecognized OIP5-AS1/miR-128-3p/SLC7A11 axis and provide a mechanistic basis for targeting ferroptosis evasion in OSCC therapy.

## 2. Materials and methods

### 2.1 Clinical tissue specimens and ethical approval

Human OSCC tissues and corresponding adjacent non-tumor oral mucosal tissues were collected from patients who underwent surgical resection at Ningbo No. 2 Hospital, Ningbo, China between October 2024 and September 2025. A total of 70 patients with primary OSCC were enrolled. In addition, oral mucosal and/or serum specimens from 65 non-cancer controls were collected when available for independent comparison. None of the enrolled OSCC patients had received chemotherapy, radiotherapy, targeted therapy, or immunotherapy before surgery. Patients with recurrent OSCC, distant metastasis at diagnosis, other malignant tumors, severe systemic inflammatory disease, or incomplete clinicopathological information were excluded.

All tumor specimens were confirmed as OSCC by at least two experienced pathologists. Adjacent non-tumor tissues were obtained from macroscopically tumor-free oral mucosa and were further verified histologically to exclude tumor cell contamination. Fresh tissues were immediately rinsed with sterile cold phosphate-buffered saline (PBS) to remove residual blood and were divided into three portions. One portion was snap-frozen in liquid nitrogen and stored at −80°C for RNA extraction. A second portion was stored at −80°C for protein extraction. The remaining portion was fixed in 4% paraformaldehyde for histological or in situ analysis when required.

Clinicopathological data, including age, sex, tumor location, tumor diameter, histological differentiation, lymph-node status, distant metastasis, and TNM stage, were collected from medical records. The study protocol was approved by the Ethics Committee of Ningbo No. 2 Hospital (approval No. PJ-NBEY-KY-2025-050-01), and written informed consent was obtained from all participants before sample collection.

### 2.2 Public dataset and bioinformatic analysis

To evaluate the expression profile of OIP5-AS1 in OSCC, the public gene-expression dataset GSE30784 was downloaded from the Gene Expression Omnibus database. The dataset contained OSCC and normal oral mucosal samples analyzed using the Affymetrix Human Genome U133 Plus 2.0 Array platform. Raw microarray data were processed using robust multi-array average normalization, followed by log2 transformation and quantile normalization. OIP5-AS1 expression was compared between OSCC and normal oral mucosal tissues.

Potential binding sites between OIP5-AS1 and miR-128-3p were predicted using LncBase Predicted v.2 and/or ENCORI/starBase (http://starbase.sysu.edu.cn/agoClipRNA.php?source=lncRNA). Candidate downstream

mRNA targets of miR-128-3p associated with ferroptosis were screened using TargetScan, miRDB, miRWalk, and ENCORI/starBase. SLC7A11 was selected for further validation because its 3’ untranslated region contained predicted miR-128-3p seed-matching sequences and because SLC7A11/xCT is a key component of the cystine/glutamate antiporter system involved in ferroptosis regulation. Wild-type and mutant binding sequences were subsequently used for dual-luciferase reporter construction.

### 2.3 Cell culture

Human OSCC cell lines SCC9, SCC15, and CAL-27, the normal human oral keratinocyte cell line HOK/NHOK, and the cisplatin-resistant OSCC cell line CAL-27/DDP were used in this study. SCC9 and SCC15 cells were cultured in a 1:1 mixture of Dulbecco’s modified Eagle’s medium and Ham’s F12 medium supplemented with 10% fetal bovine serum (FBS), 1% penicillin-streptomycin, and 400 ng/ml hydrocortisone when recommended by the cell-bank protocol. CAL-27 and CAL-27/DDP cells were maintained in high-glucose DMEM supplemented with 10% FBS and 1% penicillin-streptomycin. HOK/NHOK cells were cultured in keratinocyte serum-free medium or other recommended keratinocyte culture medium according to the supplier’s instructions. All cells were cultured at 37°C in a humidified atmosphere containing 5% CO₂. The culture medium was replaced every 2–3 days. Cells were passaged when they reached approximately 80–90% confluence. Only cells in the logarithmic growth phase were used for experiments. CAL-27/DDP cells were maintained in medium containing 1 μg/ml cisplatin to preserve the resistant phenotype. Before formal experiments, CAL-27/DDP cells were cultured in cisplatin-free complete medium for at least 72 h to avoid direct interference from maintenance cisplatin exposure. Cell identity was confirmed by short tandem repeat profiling, and all cells were routinely tested to exclude mycoplasma contamination.

### 2.4 Oligonucleotides, plasmids, and lentiviral vectors

Small interfering RNA targeting OIP5-AS1, negative-control siRNA, miR-128-3p mimics, mimic negative control, miR-128-3p inhibitor, inhibitor negative control, miR-128-3p agomir, and agomir negative control were synthesized by Shanghai GenePharma Co., Ltd (Shanghai, China). The siRNA sequence targeting OIP5-AS1 was: si-OIP5-AS1: 5′-GCAGCAUGCUGUGUGCAAA-3′. The corresponding negative-control sequence was: si-NC: 5′-GAAATGTACTTGAGCGTGGAGAC-3′. The full-length human OIP5-AS1 sequence was amplified and inserted into the pcDNA3.1(+) vector to construct the OIP5-AS1 overexpression plasmid, named pcDNA3.1-OIP5-AS1. Empty pcDNA3.1(+) vector was used as the vector control. For stable overexpression, the OIP5-AS1 sequence was cloned into a lentiviral expression vector, and the empty lentiviral vector was used as the negative control. Lentiviral packaging was performed in 293T cells using plasmid packaging according to the manufacturer’s protocol. Viral supernatants were collected 48–72 h after transfection, filtered through a 0.45-μm filter, and used for cell infection[21].

For dual-luciferase reporter assays, fragments of OIP5-AS1 containing the predicted miR-128-3p binding site were cloned downstream of the luciferase reporter gene to generate OIP5-AS1-WT. The corresponding mutant construct, OIP5-AS1-MUT, was generated by mutating the miR-128-3p seed-matching sequence. Similarly, the 3′UTR region of SLC7A11 containing the predicted miR-128-3p binding site was cloned into the luciferase reporter vector to construct SLC7A11-3′UTR-WT, while the seed-binding region was mutated to generate SLC7A11-3′UTR-MUT[22].

### 2.5 Cell transfection

For transient transfection, SCC9, SCC15, CAL-27, or CAL-27/DDP cells were seeded into 6-well plates at a density of approximately 2 × 10⁵ cells/well and cultured overnight until they reached 50–70% confluence. Before transfection, the complete medium was replaced with antibiotic-free medium. Plasmids, siRNAs, miRNA mimics, miRNA inhibitors, or corresponding negative controls were transfected using Lipofectamine 2000 or Lipofectamine 3000 according to the manufacturer’s instructions.

For each well of 6-well plate, siRNAs or miRNA oligonucleotides were used at a final concentration of 50 nmol/L, and plasmids were used at 2.0 μg/well, unless otherwise specified. The nucleic acids and transfection reagent were separately diluted in Opti-MEM medium, gently mixed, incubated at room temperature for 20 min, and then added dropwise to the cells. After 6 h of incubation, the transfection medium was replaced with fresh complete medium. Cells were harvested 24–72 h after transfection for subsequent analyses.

For stable cell-line construction, SCC9, SCC15, CAL-27, or CAL-27/DDP cells were infected with lentiviral particles carrying OIP5-AS1 or the empty vector at a multiplicity of infection of 10–20 in the presence of 8 μg/ml polybrene. After 24 h, the medium was replaced with fresh complete medium. At 72 h after infection, cells were selected using puromycin at 2 μg/ml for 7–10 days. Stable cells were maintained in medium containing a lower puromycin concentration. OIP5-AS1 overexpression efficiency was confirmed by qRT-PCR[23].

### 2.6 RNA extraction and quantitative reverse transcription PCR

Total RNA was extracted from tissues or cultured cells using TRIzol reagent according to the manufacturer’s instructions. Briefly, cells were lysed directly in culture plates using TRIzol reagent, while frozen tissues were homogenized in TRIzol on ice. Chloroform was added, and samples were vigorously shaken and incubated at room temperature for 5 min. After centrifugation at 12,000 × g for 15 min at 4°C, the upper aqueous phase was transferred to a new RNase-free tube. RNA was precipitated with isopropanol, washed with 75% ethanol, air-dried, and dissolved in RNase-free water.

RNA concentration and purity were assessed using a NanoDrop spectrophotometer. Samples with an A260/A280 ratio between 1.8 and 2.1 were used for reverse transcription. For lncRNA and mRNA detection, complementary DNA was synthesized from 500 ng to 1 μg total RNA using a reverse transcription kit. For miR-128-3p detection, reverse transcription was performed using a stem-loop miRNA reverse-transcription kit or a commercial miRNA-specific reverse-transcription system.

qRT-PCR was performed using SYBR Green PCR Master Mix on a real-time PCR detection system. The reaction mixture contained 10 μl SYBR Green mix, 0.4 μl forward primer, 0.4 μl reverse primer, 2 μl diluted cDNA, and nuclease-free water in a final volume of 20 μl. The PCR program for lncRNA and mRNA detection was as follows: 95°C for 10 min, followed by 45 cycles of 95°C for 30 s, 60°C for 30 s, and 72°C for 60 s. For miRNA detection, amplification was performed according to the miRNA qPCR kit protocol. Melting-curve analysis was performed to confirm amplification specificity. GAPDH was used as the internal control for OIP5-AS1 and mRNA targets, while U6 small nuclear RNA was used as the internal control for miR-128-3p. Relative expression levels were calculated using the 2^−ΔΔCt^ method. All samples were analyzed in triplicate. The primer sequences are listed in **Table 1[24]**.

### 2.7 RNA fluorescence *in situ* hybridization

RNA fluorescence *in situ* hybridization was performed to determine the intracellular localization and expression pattern of OIP5-AS1 and miR-128-3p. Cells were seeded onto sterile coverslips placed in 12-well plates and cultured until they reached approximately 60–70% confluence. Cells were washed twice with PBS and fixed with 4% paraformaldehyde for 15 min at room temperature. After fixation, cells were washed with PBS and permeabilized with 0.5% Triton X-100 for 15 min.

Cells were then prehybridized with hybridization buffer at 37°C for 60 min. Fluorescently labeled OIP5-AS1 and miR-128-3p probes were denatured at 73–75°C for 5 min and immediately cooled on ice. The probe solution was added to the coverslips, and hybridization was performed overnight at 37°C in a humidified chamber protected from light. A scrambled probe was used as a negative control.

After hybridization, coverslips were washed sequentially with 2× SSC, 1× SSC, and 0.5× SSC at 37–60°C to remove nonspecific signals. Nuclei were counterstained with DAPI for 10–15 min in the dark. Coverslips were mounted with anti-fade mounting medium and observed under a fluorescence microscope or confocal laser-scanning microscope. Fluorescence intensity and subcellular distribution were analyzed using ImageJ software[25].

### 2.8 WST-1 cell proliferation assay

Cell proliferation was assessed using a WST-1 assay. After transfection, SCC9 and SCC15 cells were digested, resuspended, counted, and seeded into 96-well plates at a density of 1 × 10³ cells/well in 100 μl complete medium. Each group contained at least five technical replicates. At 0, 24, 48, 72, 96, and 120 h after seeding, 10 μl WST-1 reagent was added to each well, followed by incubation at 37°C for 2 h. Absorbance was measured using a microplate reader at 450 nm, with 630 or 650 nm as the reference wavelength when available. Cell proliferation curves were generated according to the optical density values at each time point[26].

### 2.9 CCK-8 assay and cisplatin sensitivity analysis

Cell viability and cisplatin sensitivity were determined using the CCK-8 assay. CAL-27 and CAL-27/DDP cells were seeded into 96-well plates at a density of 3 to 5 × 10³ cells/well and cultured overnight. Cells were then treated with serial concentrations of cisplatin, such as 0, 1, 2, 4, 8, 16, 32, and 64 μg/ml, for 48 h. For rescue experiments, cells were transfected with OIP5-AS1 overexpression vector, miR-128-3p mimics, or their respective controls before cisplatin exposure. After treatment, 10 μl CCK-8 reagent was added to each well containing 100 μl culture medium. Cells were incubated at 37°C for 2 h, and absorbance was measured at 450 nm. Cell viability was calculated relative to the untreated control group. The half-maximal inhibitory concentration of cisplatin was calculated using nonlinear regression analysis. The resistance index was calculated as: Resistance index = IC₅₀ of CAL-27/DDP cells / IC₅₀ of parental CAL-27 cells. For fixed-dose cisplatin experiments, the cisplatin concentration was selected based on the IC₅₀ value obtained in preliminary assays and was stated in the corresponding figure legends[27].

### 2.10 Colony formation assay

For colony formation assays, transfected SCC9, SCC15, CAL-27, or CAL-27/DDP cells were digested into single-cell suspensions and seeded into 6-well plates at a density of 500–2,000 cells/well, depending on the growth rate of each cell line. For cisplatin-response experiments, cells were treated with the indicated concentration of cisplatin after cell attachment, and the medium was replaced every 3 days. Cells were cultured for 10–14 days until visible colonies appeared. Colonies were washed twice with PBS, fixed with 4% paraformaldehyde for 30 min, and stained with 0.1% crystal violet for 30 min at room temperature. Plates were gently rinsed with water and air-dried. Colonies containing more than 50 cells were counted under a microscope. Colony numbers were quantified using ImageJ software, and the colony formation rate was calculated relative to the corresponding control group.

### 2.11 Wound-healing assay

Cell migration was evaluated using a wound-healing assay. Transfected SCC9 and SCC15 cells were seeded into 6-well plates and cultured until they reached approximately 90–100% confluence. To minimize the influence of proliferation on wound closure, cells were treated with 10 μg/ml mitomycin C for 2 h when appropriate. A straight scratch was then made in the cell monolayer using a sterile 200-μl pipette tip. Detached cells were removed by washing three times with PBS, and the medium was replaced with serum-free or low-serum medium. Images were captured at 0 h and 24 or 48 h after scratching using an inverted microscope. The wound area was measured using ImageJ software. The wound-healing rate was calculated using the following formula: Wound-healing rate (%) = (initial wound area-wound area at indicated time point)/initial wound area × 100%. Each experiment was repeated independently at least three times[28].

### 2.12 Transwell migration and invasion assays

Cell migration and invasion were assessed using Transwell chambers with 8-μm pores. For the migration assay, transfected cells were resuspended in serum-free medium and seeded into the upper chamber at a density of 5 × 10⁴ to 1 × 10⁵ cells/well. The lower chamber was filled with 600 μl complete medium containing 10–20% FBS as a chemoattractant. For the invasion assay, the upper chamber was pre-coated with Matrigel diluted in serum-free medium and incubated at 37°C for 4–5 h to allow gel formation. Transfected cells were then seeded into the Matrigel-coated upper chamber in serum-free medium. After incubation for 24 h for migration or 24–48 h for invasion, non-migrated or non-invaded cells on the upper surface of the membrane were gently removed using cotton swabs. Cells that migrated or invaded to the lower surface of the membrane were fixed with 4% paraformaldehyde or methanol for 20–30 min and stained with 0.1% crystal violet for 20 min. Membranes were washed with PBS and air-dried. Images were captured under an inverted microscope, and cells were counted in five randomly selected fields per membrane. The average cell number was used for statistical analysis[29].

### 2.13 Flow-cytometric analysis of apoptosis

Cell apoptosis was detected using an Annexin V-FITC/PI apoptosis detection kit. Briefly, transfected cells or cisplatin-treated cells were collected, washed twice with cold PBS, and resuspended in 1× binding buffer at a density of approximately 1 × 10⁶ cells/ml. A total of 100–200 μl cell suspension was transferred to a flow-cytometry tube, followed by addition of Annexin V-FITC and propidium iodide according to the kit protocol. Samples were gently mixed and incubated for 15–20 min at room temperature in the dark. After incubation, binding buffer was added, and samples were analyzed by flow cytometry within 1 h. Early apoptotic cells were defined as Annexin V-positive and PI-negative, while late apoptotic or necrotic cells were defined as Annexin V-positive and PI-positive. The total apoptotic rate was calculated as the sum of early and late apoptotic cells[30].

### 2.14 Western blot analysis

Total protein was extracted from cultured cells or tumor tissues using ice-cold RIPA lysis buffer supplemented with protease and phosphatase inhibitors. Tissue samples were homogenized on ice before lysis. Lysates were incubated on ice for 30 min and centrifuged at 12,000 × g for 15 min at 4°C. The supernatant was collected, and protein concentration was measured using a BCA protein assay kit. Equal amounts of protein, 30 μg per lane, were mixed with loading buffer, boiled at 95°C for 5 min, and separated by 10–12% SDS-PAGE. Proteins were transferred onto PVDF membranes. Membranes were blocked with 5% non-fat milk or 5% bovine serum albumin in TBST for 1 h at room temperature and then incubated overnight at 4°C with primary antibodies against E-cadherin, N-cadherin, Vimentin, SLC7A11/xCT, GPX4, TFRC, GAPDH, or β-actin. After washing three times with TBST, membranes were incubated with horseradish peroxidase-conjugated secondary antibodies for 1 h at room temperature. Protein bands were visualized using an enhanced chemiluminescence detection system. Band intensity was quantified using ImageJ software and normalized to GAPDH or β-actin[31].

### 2.15 Dual-luciferase reporter assay

Dual-luciferase reporter assays were performed to validate the direct interaction between OIP5-AS1 and miR-128-3p, as well as between miR-128-3p and SLC7A11. The OIP5-AS1 fragment containing the predicted miR-128-3p binding site was inserted into the luciferase reporter vector to generate OIP5-AS1-WT. A mutant sequence with substitution of the seed-matching nucleotides was used to generate OIP5-AS1-MUT. Similarly, the SLC7A11 3′UTR fragment containing the predicted miR-128-3p binding site was cloned to generate SLC7A11-WT, and the corresponding mutant construct was generated as SLC7A11-MUT. SCC9, SCC15, CAL-27/DDP, or HEK293T cells were seeded into 24-well plates and cultured until they reached 60–70% confluence. Cells were co-transfected with the reporter plasmid and miR-128-3p mimics or mimic negative control using Lipofectamine 2000 or Lipofectamine 3000[32].

### 2.16 Measurement of intracellular reactive oxygen species

Intracellular reactive oxygen species were detected using DCFH-DA staining. After transfection or drug treatment, cells were washed with PBS and incubated with serum-free medium containing 10 μM DCFH-DA at 37°C for 30 min in the dark. Cells were then washed three times with serum-free medium or PBS to remove excess probe. For flow-cytometric detection, cells were digested, collected, resuspended in PBS, and analyzed immediately using a flow cytometer with excitation at 488 nm. The mean fluorescence intensity was recorded and compared among groups. For fluorescence microscopy, stained cells were observed under a fluorescence microscope, and fluorescence intensity was quantified using ImageJ software. When lipid-specific ROS measurement is required, cells can also be stained with C11-BODIPY 581/591 according to the manufacturer’s instructions. This assay is recommended because lipid peroxidation is more specific for ferroptosis than total ROS[33].

### 2.17 Measurement of malondialdehyde

Malondialdehyde, a product of lipid peroxidation, was measured using an MDA assay kit. After transfection or treatment, cells were collected, washed with cold PBS, and lysed in MDA extraction buffer. Cell lysates were sonicated on ice and centrifuged at 12,000 × g for 10 min at 4°C. The supernatant was collected for MDA detection and protein quantification. According to the kit protocol, the supernatant was mixed with thiobarbituric acid reaction solution and heated at 100°C for 90 min. Samples were then cooled on ice and centrifuged. The absorbance of the supernatant was measured at 450, 532, and 600 nm using a microplate reader. MDA content was calculated according to the kit formula and normalized to total protein concentration. Results were expressed as nmol MDA per mg protein.

### 2.18 Measurement of reduced glutathione

Reduced glutathione levels were measured using a GSH assay kit. Cells were collected, washed with PBS, and lysed according to the manufacturer’s protocol. Cell suspensions were sonicated on ice and centrifuged to obtain the supernatant. To remove protein interference, the supernatant was mixed with deproteinization reagent when required and centrifuged again. The processed samples were mixed with detection reagent and incubated at room temperature for the indicated time. Absorbance was measured at 405 or 412 nm using a microplate reader. A standard curve was generated using serially diluted GSH standards. GSH levels were normalized to protein concentration and expressed as μmol/g protein or μmol/mg protein according to the kit instructions.

### 2.19 Measurement of intracellular ferrous iron

Intracellular ferrous iron levels were detected using FerroOrange staining. Cells were seeded into confocal dishes or 24-well plates and subjected to the indicated transfection or treatment. The FerroOrange stock solution was diluted in serum-free medium to a final concentration of 1 μM. Cells were washed with PBS and incubated with FerroOrange working solution at 37°C for 30 min in the dark. After staining, cells were washed gently with PBS and immediately observed under a fluorescence microscope. Red fluorescence intensity represented intracellular Fe²⁺ levels. For quantitative analysis, images were captured using identical exposure settings, and fluorescence intensity was analyzed using ImageJ software. At least five random fields were analyzed for each group.

### 2.20 Ferroptosis inhibitor and inducer validation

To further confirm whether the observed cell death and molecular changes were associated with ferroptosis, pharmacological rescue experiments were performed when indicated. Cells were pretreated with the ferroptosis inhibitor ferrostatin-1 or the iron chelator deferoxamine before OIP5-AS1 knockdown, miR-128-3p overexpression, or cisplatin exposure. In parallel, ferroptosis inducers such as erastin or RSL3 were used as positive controls. After treatment, cell viability, MDA, GSH, ROS, Fe²⁺, and ferroptosis-related proteins were assessed as described above. Reversal of OIP5-AS1 knockdown- or miR-128-3p mimic-induced effects by ferroptosis inhibitors was considered supportive evidence that the OIP5-AS1/miR-128-3p axis regulated OSCC cell survival through ferroptosis[34].

### 2.21 *In vivo* xenograft tumor model

Animal experiments were approved by theNingbo Institute of Life and Health Industry Institutional Animal Care and Use Committee (GK-2024-XM-0103) and were performed in accordance with institutional guidelines for animal welfare. Male BALB/c nude mice aged 4-6 weeks and weighing 18-22 g were purchased from Shanghai Experimental Animal Center. Mice were maintained under specific pathogen-free conditions with controlled temperature, humidity, and a 12-h light/dark cycle. Sterile food and water were provided ad libitum. For the xenograft assay, SCC9 cells stably transduced with OIP5-AS1 overexpression lentivirus or negative-control lentivirus were harvested during the logarithmic growth phase. Cells were washed twice with PBS and resuspended in a mixture of PBS and Matrigel. A total of 5 × 10⁶ cells in 100 μl suspension were subcutaneously injected into the flank of each nude mouse. Mice were randomly divided into the following groups, with n = 6 mice per group: OE-NC + agomir-control, OE-OIP5-AS1 + agomir-control, OE-OIP5-AS1 + miR-128-3p agomir. For miR-128-3p rescue *in vivo*, mice in the OE-OIP5-AS1 + miR-128-3p agomir group received intratumoral injections of chemically modified miR-128-3p agomir. The control groups received agomir-control. Agomir treatment was performed every 4 days after tumors became palpable or beginning 7 days after cell injection. Tumor volume and mouse body weight were measured every 4 days. Tumor volume was calculated using the following formula: Tumor volume = length × width²/2. At 28 days after tumor-cell injection, or earlier if humane endpoints were reached, mice were euthanized. Tumors were excised, photographed, weighed, and divided for subsequent analyses. Tumor tissues were snap-frozen for qRT-PCR and Western blot analysis or fixed in 4% paraformaldehyde for histological examination. OIP5-AS1 and miR-128-3p levels in xenograft tumors were detected by qRT-PCR. SLC7A11/xCT, GPX4, and TFRC protein levels were measured by Western blot. Ferroptosis-related biochemical indicators, including MDA, GSH, ROS, and Fe²⁺, were measured in tumor homogenates when sufficient tissue was available.

### 2.22 Statistical analysis

All *in vitro* experiments were performed using at least three independent biological replicates unless otherwise stated. Data are presented as the mean ± standard deviation. Statistical analyses were conducted using GraphPad Prism and SPSS software. For comparisons between two groups, Student’s t-test was used for normally distributed data. Paired t-test was used for paired tumor and adjacent non-tumor tissue comparisons. For comparisons among three or more groups, one-way analysis of variance followed by Tukey’s post hoc test was used. For tumor growth curves and time-course cell viability assays, two-way repeated-measures analysis of variance was applied when appropriate. Correlations between OIP5-AS1, miR-128-3p, and ferroptosis-related genes were analyzed using Pearson or Spearman correlation analysis depending on data distribution. Associations between OIP5-AS1 expression and clinicopathological parameters were analyzed using the χ² test or Fisher’s exact test. The value of *P < 0.05* was considered statistically significant.

## 3. Results

### 3.1 OIP5-AS1 was upregulated in OSCC tissues and cells and inversely correlated with miR-128-3p expression

To identify lncRNAs potentially involved in OSCC progression, we first analyzed the publicly available OSCC microarray dataset GSE30784, which included 167 OSCC tissues and 45 normal oral mucosal tissues. Differential expression analysis revealed that OIP5-**AS1 was significantly upregulated in OSCC tissues compared with normal oral mucosa (Figure 1A**). Consistently, qRT-PCR validation in clinical samples demonstrated markedly elevated OIP5-AS1 expression and significantly reduced miR-128-3p expression in OSCC tissues relative to adjacent non-tumor tissues (**Figure 1B&C**). Similar expression patterns were observed in OSCC cells, as CAL-27 cells exhibited substantially increased OIP5-AS1 expression and decreased miR-128-3p expression compared with normal HOK (**Figure 1D**). Bioinformatic prediction further identified complementary binding sites between OIP5-AS1 and miR-128-3p (**Figure 1E**). Moreover, correlation analysis demonstrated a significant inverse correlation between OIP5-AS1 and miR-128-3p expression in OSCC tissues (**Figure 1F**), suggesting that OIP5-AS1 may negatively regulate miR-128-3p expression in OSCC. Clinicopathological analysis further showed that elevated OIP5-AS1 expression was significantly associated with advanced clinical stage, lymph-node metastasis, and distant metastasis, whereas no significant association was observed with age, sex, or tumor location (**Table 2**). Collectively, these findings indicate that OIP5-AS1 is aberrantly upregulated in OSCC and may function as an oncogenic lncRNA through negative regulation of miR-128-3p.

**Figure 1.**
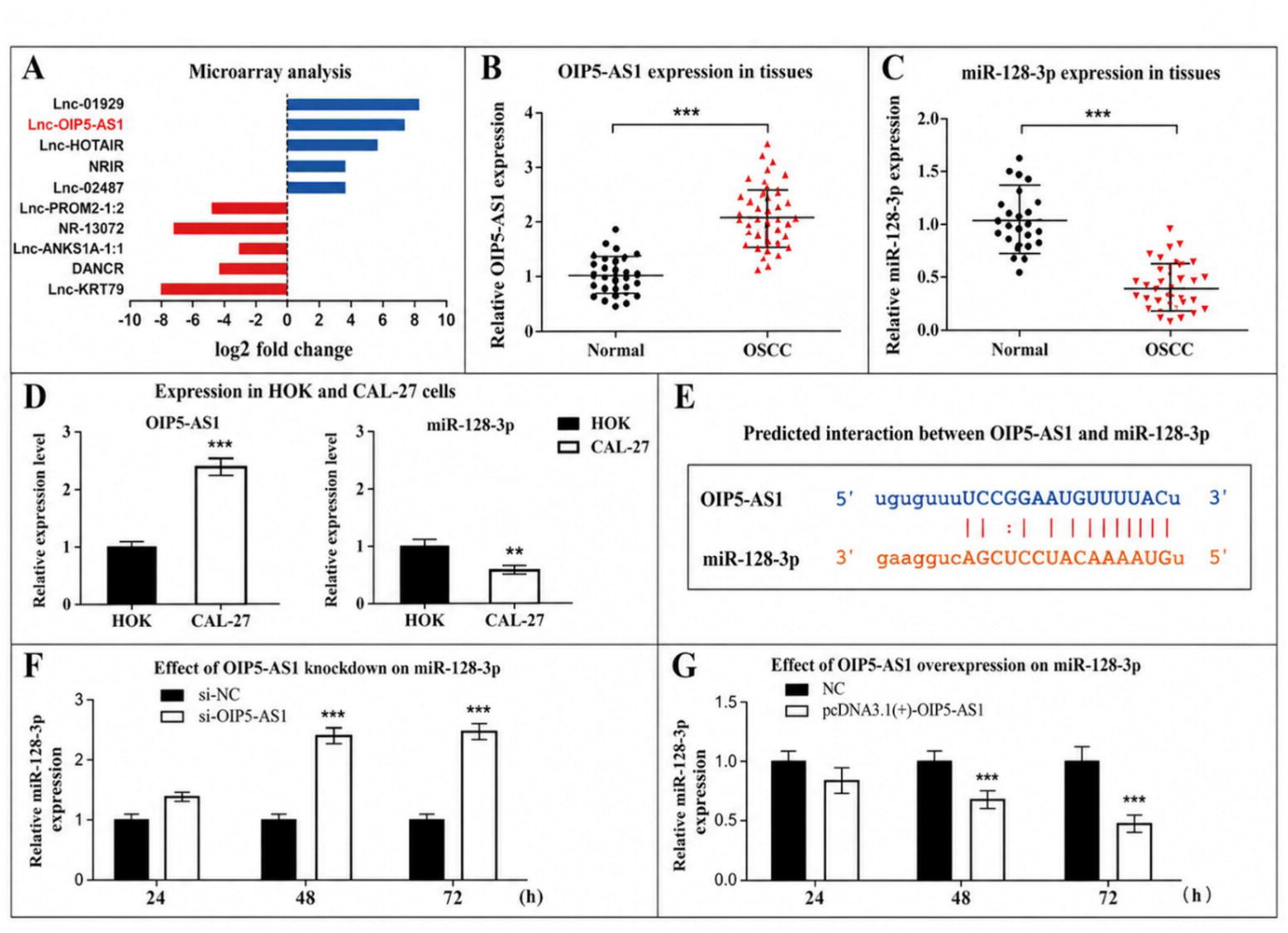
OIP5-AS1 was upregulated in OSCC tissues and cells and inversely correlated with miR-128-3p expression. (a) Differential lncRNA expression analysis based on the GSE30784 dataset showing significantly dysregulated lncRNAs in OSCC tissues compared with normal oral mucosa. OIP5-AS1 was markedly upregulated in OSCC tissues. (b-c) qRT-PCR analysis of OIP5-AS1 and miR-128-3p expression in clinical OSCC tissues and adjacent non-tumor tissues. (d) Relative expression levels of OIP5-AS1 and miR-128-3p in HOK and CAL-27 cells detected by qRT-PCR. (e) Predicted complementary binding sites between OIP5-AS1 and miR-128-3p identified by bioinformatic analysis. (f-g) qRT-PCR analysis showing the effects of OIP5-AS1 knockdown or overexpression on miR-128-3p expression at different time points. Data are expressed as mean ± SD from three independent experiments. **p < 0.01, ***p < 0.001.

### 3.2 OIP5-AS1 promoted OSCC cell proliferation, migration, invasion, EMT, and cell-cycle progression

To investigate the biological role of OIP5-AS1 in OSCC, SCC9 and SCC15 cells were transfected with si-OIP5-AS1, si-NC, pcDNA3.1-OIP5-AS1, or empty vector, and transfection efficiency was confirmed by qRT-PCR (**Figure 2A**). Functional assays demonstrated that OIP5-AS1 exerted a marked oncogenic effect in OSCC cells. WST-1 assays showed that silencing OIP5-AS1 significantly suppressed cell proliferation, whereas OIP5-AS1 overexpression markedly enhanced proliferative activity in both SCC9 and SCC15 cells (**Figure 2B**). Consistently, colony formation assays revealed that OIP5-AS1 knockdown markedly reduced colony-forming ability, while ectopic OIP5-AS1 expression significantly increased colony numbers (**Figure 2C**). Wound-healing assays further demonstrated that OIP5-AS1 depletion impaired migratory capacity, whereas OIP5-AS1 overexpression accelerated wound closure in both OSCC cell lines (**Figure 2D**). Similarly, Transwell invasion assays showed that OIP5-AS1 knockdown significantly inhibited invasive potential, whereas OIP5-AS1 overexpression markedly promoted cell invasion (**Figure 2E**). Since EMT is closely associated with tumor invasion and metastasis, EMT-related proteins were further examined by Western blotting. OIP5-AS1 silencing increased the epithelial marker E-cadherin while decreasing the mesenchymal markers N-cadherin and Vimentin, whereas OIP5-AS1 overexpression produced the opposite effects (**Figure 2F**), indicating that OIP5-AS1 promotes EMT progression in OSCC cells. In addition, flow-cytometric analysis demonstrated that OIP5-AS1 knockdown induced G0/G1-phase arrest and reduced the proportion of S-phase cells, whereas OIP5-AS1 overexpression promoted cell-cycle progression by decreasing the G0/G1-phase population and increasing the S-phase population (**Figure 2G**). Annexin V-FITC/PI staining further showed that OIP5-AS1 depletion significantly increased apoptosis, whereas OIP5-AS1 overexpression reduced apoptotic cell death in both SCC9 and SCC15 cells (**Figure 2H**). Collectively, these findings indicate that OIP5-AS1 promotes malignant phenotypes of OSCC cells by enhancing proliferation, migration, invasion, EMT, and cell-cycle progression while suppressing apoptosis.

**Figure 2.**
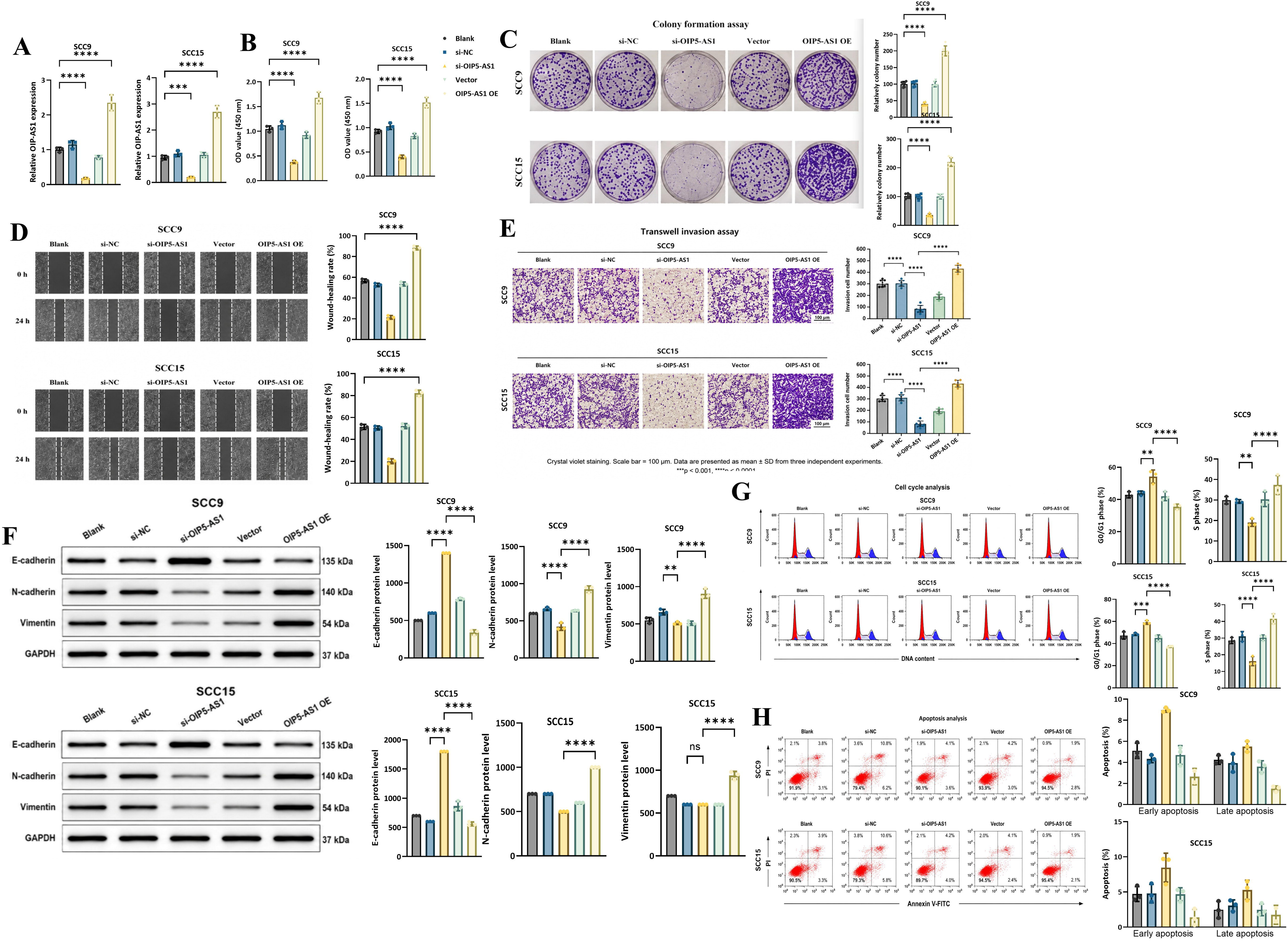
OIP5-AS1 promoted proliferation, migration, invasion, EMT, and cell-cycle progression in OSCC cells. (a) qRT-PCR analysis confirming the transfection efficiency of OIP5-AS1 knockdown and overexpression in SCC9 and SCC15 cells. (b) WST-1 assays showing the effects of OIP5-AS1 on cell proliferation. (c) Representative colony formation images and quantitative analysis showing altered clonogenic ability after OIP5-AS1 knockdown or overexpression. (d) Representative wound-healing assay images and quantitative migration analysis in SCC9 and SCC15 cells. (e) Representative Transwell invasion images and quantitative analysis showing the effects of OIP5-AS1 on invasive capacity. (f) Western blot analysis and quantitative protein expression of E-cadherin, N-cadherin, and Vimentin following OIP5-AS1 modulation. (g) Representative flow-cytometric histograms and quantitative analysis of cell-cycle distribution in SCC9 and SCC15 cells. (h) Representative Annexin V-FITC/PI flow-cytometric plots and quantitative apoptosis analysis following OIP5-AS1 knockdown or overexpression. Data are expressed as mean ± SD from three independent experiments. ***p < 0.001, ****p < 0.0001.

### 3.3 OIP5-AS1 directly interacted with miR-128-3p and negatively regulated miR-128-3p expression

As the inverse expression pattern between OIP5-AS1 and miR-128-3p in OSCC tissues and cells, we next investigated whether OIP5-AS1 directly regulates miR-128-3p. Bioinformatic prediction using LncBase Predicted v.2 identified a putative complementary binding site between OIP5-AS1 and miR-128-3p (**Figure 3A**). To validate this regulatory relationship, OIP5-AS1 expression was either silenced or overexpressed in SCC9 and SCC15 cells, followed by qRT-PCR analysis of miR-128-3p expression. OIP5-AS1 knockdown significantly increased miR-128-3p expression, whereas OIP5-AS1 overexpression markedly decreased miR-128-3p expression in both OSCC cell lines (**Figure 3B**). Furthermore, dual-luciferase reporter assays demonstrated that co-transfection of miR-128-3p mimics significantly reduced the luciferase activity of the OIP5-AS1 wild-type reporter, while mutation of the predicted miR-128-3p binding site abolished this inhibitory effect in both SCC9 and SCC15 cells (**Figure 3C**). Correlation analysis further revealed a significant inverse relationship between OIP5-AS1 and miR-128-3p expression in OSCC tissues (**Figure 3D**), supporting the existence of a negative regulatory interaction between these two molecules. Collectively, these findings indicate that OIP5-AS1 directly binds to miR-128-3p and may function as a competing endogenous RNA to negatively regulate miR-128-3p expression in OSCC cells.

**Figure 3.**
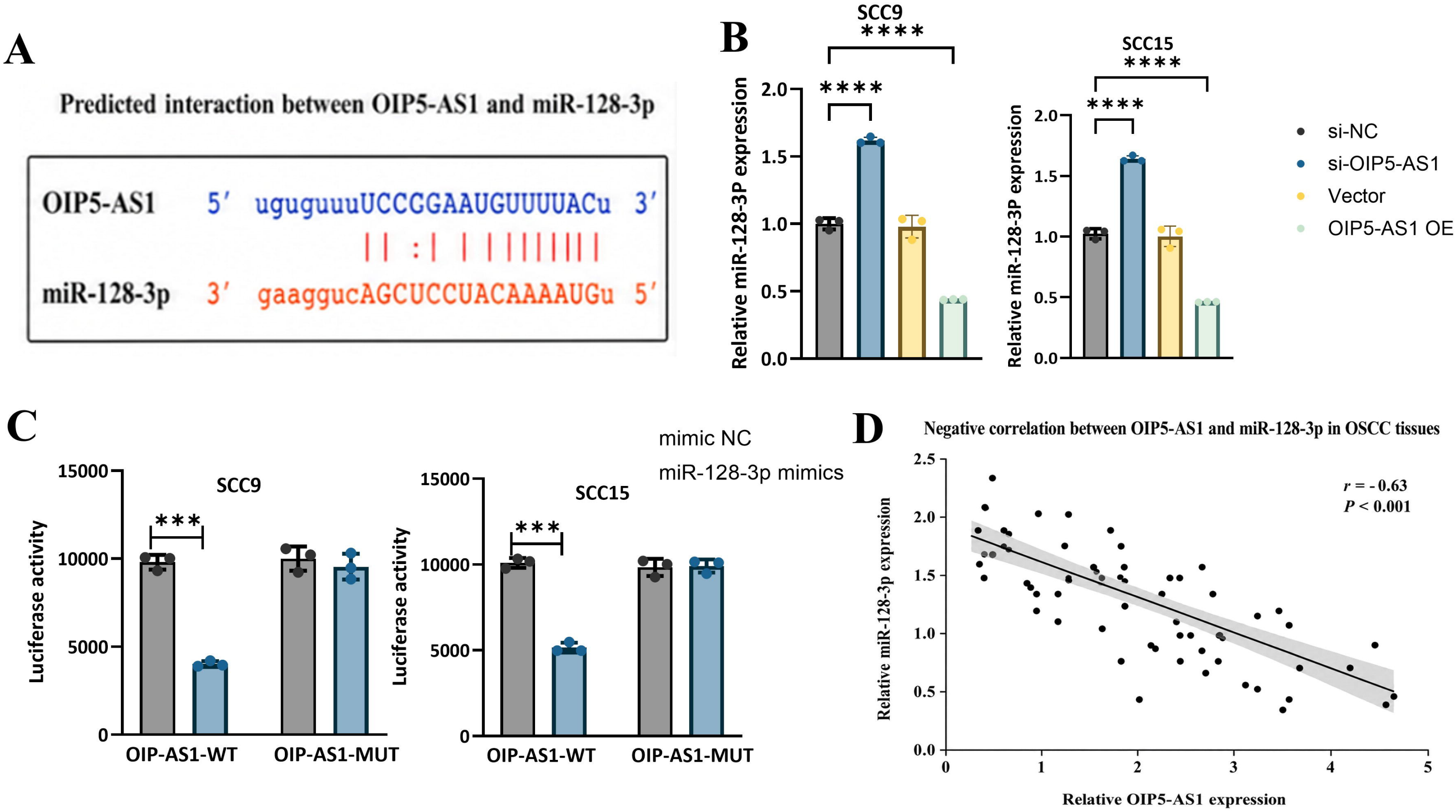
OIP5-AS1 directly interacted with miR-128-3p and negatively regulated miR-128-3p expression. (a) Predicted interaction sites between OIP5-AS1 and miR-128-3p identified using LncBase Predicted v.2. (b) qRT-PCR analysis showing that OIP5-AS1 knockdown increased miR-128-3p expression, whereas OIP5-AS1 overexpression reduced miR-128-3p expression in SCC9 and SCC15 cells. (c) Dual-luciferase reporter assays demonstrating that miR-128-3p mimics significantly reduced luciferase activity of the OIP5-AS1-WT reporter but not the mutant reporter. (d) Correlation analysis between OIP5-AS1 and miR-128-3p expression in OSCC tissues. Data are expressed as mean ± SD from three independent experiments. ***p < 0.001, ****p < 0.0001.

### 3.4 OIP5-AS1 suppressed ferroptosis in OSCC cells

To determine whether OIP5-AS1 regulates ferroptosis in OSCC, ferroptosis-related proteins were first examined in clinical tissues. Western blot analysis demonstrated that SLC7A11/xCT and GPX4 expression levels were significantly elevated in OSCC tissues compared with adjacent normal tissues, whereas TFRC expression was markedly reduced (**Figure 4A**), suggesting that ferroptosis is suppressed in OSCC. We next investigated whether OIP5-AS1 modulates ferroptosis-related signaling in SCC9 and SCC15 cells. OIP5-AS1 knockdown significantly decreased SLC7A11/xCT and GPX4 expression while increasing TFRC expression, whereas OIP5-AS1 overexpression produced the opposite effects (**Figure 4B**). Quantitative analysis showed that silencing OIP5-AS1 reduced SLC7A11/xCT and GPX4 expression to approximately 0.4–0.6-fold of control levels, whereas OIP5-AS1 overexpression increased their expression to approximately 1.5–1.8-fold. In contrast, TFRC expression was significantly elevated following OIP5-AS1 depletion and decreased after OIP5-AS1 overexpression. Consistent with these findings, ferroptosis-associated biochemical indicators further confirmed the inhibitory role of OIP5-AS1 in ferroptosis. OIP5-AS1 knockdown markedly increased intracellular ROS accumulation, MDA content, and Fe²⁺ levels while significantly decreasing intracellular GSH levels. Conversely, OIP5-AS1 overexpression reduced ROS, MDA, and Fe²⁺ accumulation and restored GSH content in both SCC9 and SCC15 cells (**Figure 4C–F**). Transmission electron microscopy further revealed that OIP5-AS1 silencing induced characteristic ferroptosis-associated mitochondrial abnormalities, including mitochondrial shrinkage, increased membrane density, and reduced mitochondrial cristae, whereas these ultrastructural changes were markedly attenuated in OIP5-AS1-overexpressing cells (**Figure 4G**). Collectively, these findings indicate that OIP5-AS1 suppresses ferroptosis in OSCC cells by enhancing the SLC7A11/xCT–GPX4 antioxidant defense axis and limiting iron-dependent lipid peroxidation.

**Figure 4.**
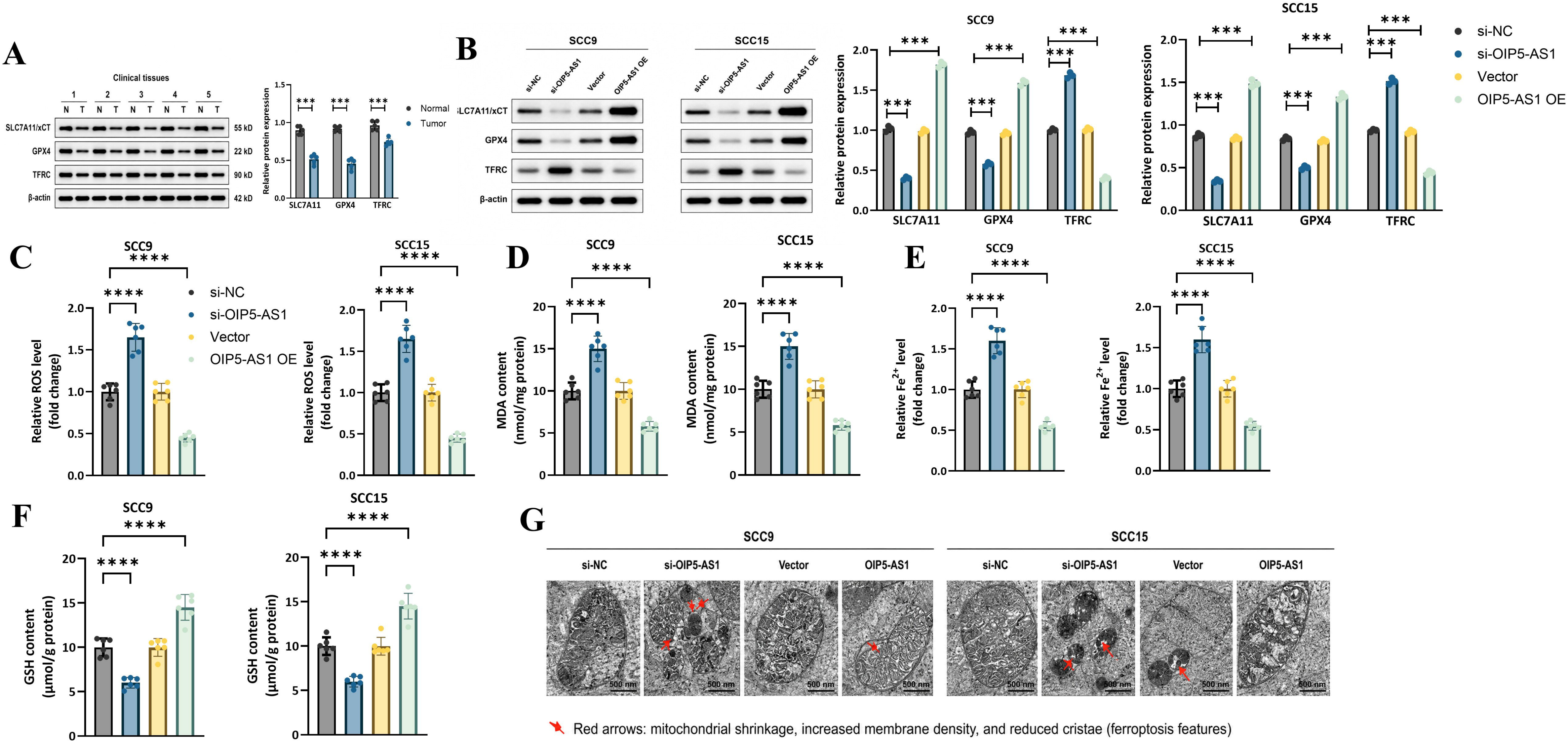
OIP5-AS1 suppressed ferroptosis in OSCC cells through the SLC7A11/xCT–GPX4 axis. (a) Western blot analysis and quantitative protein expression of SLC7A11/xCT, GPX4, and TFRC in clinical OSCC tissues and adjacent normal tissues. (b) Western blot analysis and quantitative protein expression of SLC7A11/xCT, GPX4, and TFRC following OIP5-AS1 knockdown or overexpression in SCC9 and SCC15 cells. (c-f) Quantitative analysis of intracellular ROS levels, MDA content, Fe²⁺ levels, and GSH content after OIP5-AS1 modulation in SCC9 and SCC15 cells. (g) Representative transmission electron microscopy images showing ferroptosis-associated mitochondrial morphological changes after OIP5-AS1 knockdown or overexpression. Red arrows indicate mitochondrial shrinkage, increased membrane density, and reduced cristae. Data are expressed as mean ± SD from three independent experiments. ***p < 0.001, ****p < 0.0001.

### 3.5 miR-128-3p directly targeted SLC7A11/xCT and promoted ferroptosis in OSCC cells

To investigate the downstream mechanism by which miR-128-3p regulates ferroptosis in OSCC, potential ferroptosis-related targets of miR-128-3p were predicted using online databases. Bioinformatic analysis identified two putative miR-128-3p binding sites within the 3′UTR of SLC7A11, located at positions 402–408 and 1336–1342 (**Figure 5A**). Because SLC7A11 encodes xCT, a critical component of the cystine/glutamate antiporter system Xc−, SLC7A11/xCT was selected for further validation. Dual-luciferase reporter assays demonstrated that miR-128-3p mimics significantly decreased the luciferase activity of the wild-type SLC7A11 3′UTR reporter, whereas mutation of the predicted miR-128-3p binding sites abolished this inhibitory effect in both SCC9 and SCC15 cells (**Figure 5B**), confirming that SLC7A11 is a direct downstream target of miR-128-3p. We next examined whether miR-128-3p regulates ferroptosis-related signaling in OSCC cells. Western blot analysis showed that transfection with miR-128-3p mimics significantly reduced SLC7A11/xCT and GPX4 expression while increasing TFRC expression, whereas inhibition of miR-128-3p produced the opposite effects in both SCC9 and SCC15 cells (**Figure 5C&D**). Quantitative analysis further demonstrated that miR-128-3p overexpression reduced SLC7A11/xCT and GPX4 expression to approximately 0.4–0.6-fold of control levels, whereas miR-128-3p inhibition increased their expression to approximately 1.4–1.7-fold. In contrast, TFRC expression was markedly increased after miR-128-3p overexpression and reduced following miR-128-3p inhibition. Consistently, miR-128-3p mimics significantly increased intracellular ROS accumulation, MDA production, and Fe²⁺ levels while decreasing intracellular GSH content, indicating enhanced ferroptosis. Conversely, inhibition of miR-128-3p attenuated oxidative stress and restored antioxidant capacity (**Figure 5E–H**). Transmission electron microscopy further revealed that miR-128-3p overexpression induced characteristic ferroptosis-associated mitochondrial alterations, including mitochondrial shrinkage, increased membrane density, and reduced mitochondrial cristae, whereas inhibition of miR-128-3p alleviated these ultrastructural abnormalities (**Figure 5I**). Collectively, these findings indicate that miR-128-3p promotes ferroptosis in OSCC cells by directly targeting SLC7A11/xCT and suppressing the SLC7A11/xCT–GPX4 antioxidant defense axis.

**Figure 5.**
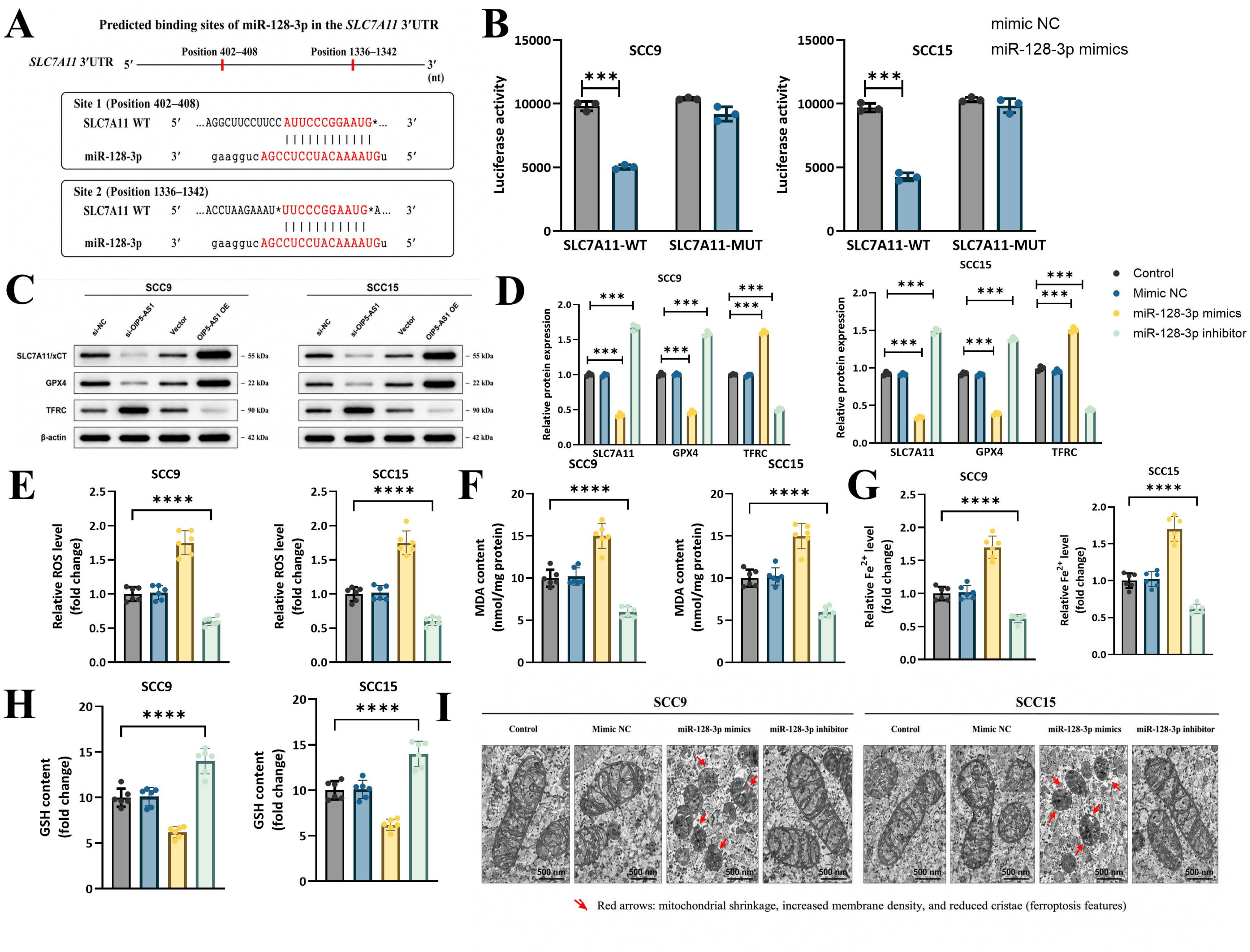
miR-128-3p directly targeted SLC7A11/xCT and promoted ferroptosis in OSCC cells. (a) Predicted binding sites of miR-128-3p within the SLC7A11 3′UTR. (b) Dual-luciferase reporter assays confirming direct targeting of SLC7A11 by miR-128-3p in SCC9 and SCC15 cells. (c-d) Western blot analysis and quantitative protein expression of SLC7A11/xCT, GPX4, and TFRC following miR-128-3p overexpression or inhibition. (e-h) Quantitative analysis of intracellular ROS levels, MDA content, Fe²⁺ levels, and GSH content after miR-128-3p modulation in SCC9 and SCC15 cells. (i) Representative transmission electron microscopy images showing ferroptosis-associated mitochondrial changes following miR-128-3p overexpression or inhibition. Red arrows indicate mitochondrial shrinkage, increased membrane density, and reduced cristae. Data are expressed as mean ± SD from three independent experiments. ***p < 0.001, ****p < 0.0001.

### 3.6 miR-128-3p reversed OIP5-AS1-mediated ferroptosis suppression in OSCC cells

To determine whether miR-128-3p is involved in OIP5-AS1-mediated ferroptosis regulation, rescue experiments were performed in SCC9 and SCC15 cells by co-transfecting pcDNA3.1-OIP5-AS1 with miR-128-3p mimics. qRT-PCR analysis demonstrated that OIP5-AS1 overexpression significantly reduced miR-128-3p expression, whereas co-transfection with miR-128-3p mimics partially restored miR-128-3p levels in both OSCC cell lines (**Figure 6A&B**). Western blot analysis further showed that OIP5-AS1 overexpression increased the expression of SLC7A11/xCT and GPX4 while decreasing TFRC expression. Importantly, restoration of miR-128-3p partially reversed these effects, as SLC7A11/xCT and GPX4 levels were significantly reduced and TFRC expression was elevated in the rescue group compared with the OIP5-AS1 overexpression group (**Figure 6C**). These findings suggested that miR-128-3p counteracts the anti-ferroptotic effects mediated by OIP5-AS1. Consistently, ferroptosis-associated biochemical assays demonstrated that OIP5-AS1 overexpression significantly reduced intracellular ROS accumulation, MDA production, and Fe²⁺ levels while increasing GSH content, indicating suppression of ferroptosis. However, reintroduction of miR-128-3p restored ROS and MDA accumulation, increased intracellular Fe²⁺ levels, and reduced GSH content in both SCC9 and SCC15 cells (**Figure 6D–G**). Transmission electron microscopy further revealed that OIP5-AS1 overexpression largely preserved mitochondrial morphology, whereas restoration of miR-128-3p re-induced typical ferroptosis-associated mitochondrial alterations, including mitochondrial shrinkage, increased membrane density, and reduced mitochondrial cristae (**Figure 6H**). Collectively, these findings demonstrate that miR-128-3p partially reverses OIP5-AS1-mediated ferroptosis suppression, indicating that OIP5-AS1 inhibits ferroptosis in OSCC cells, at least in part, through the miR-128-3p/SLC7A11/xCT–GPX4 signaling axis.

**Figure 6.**
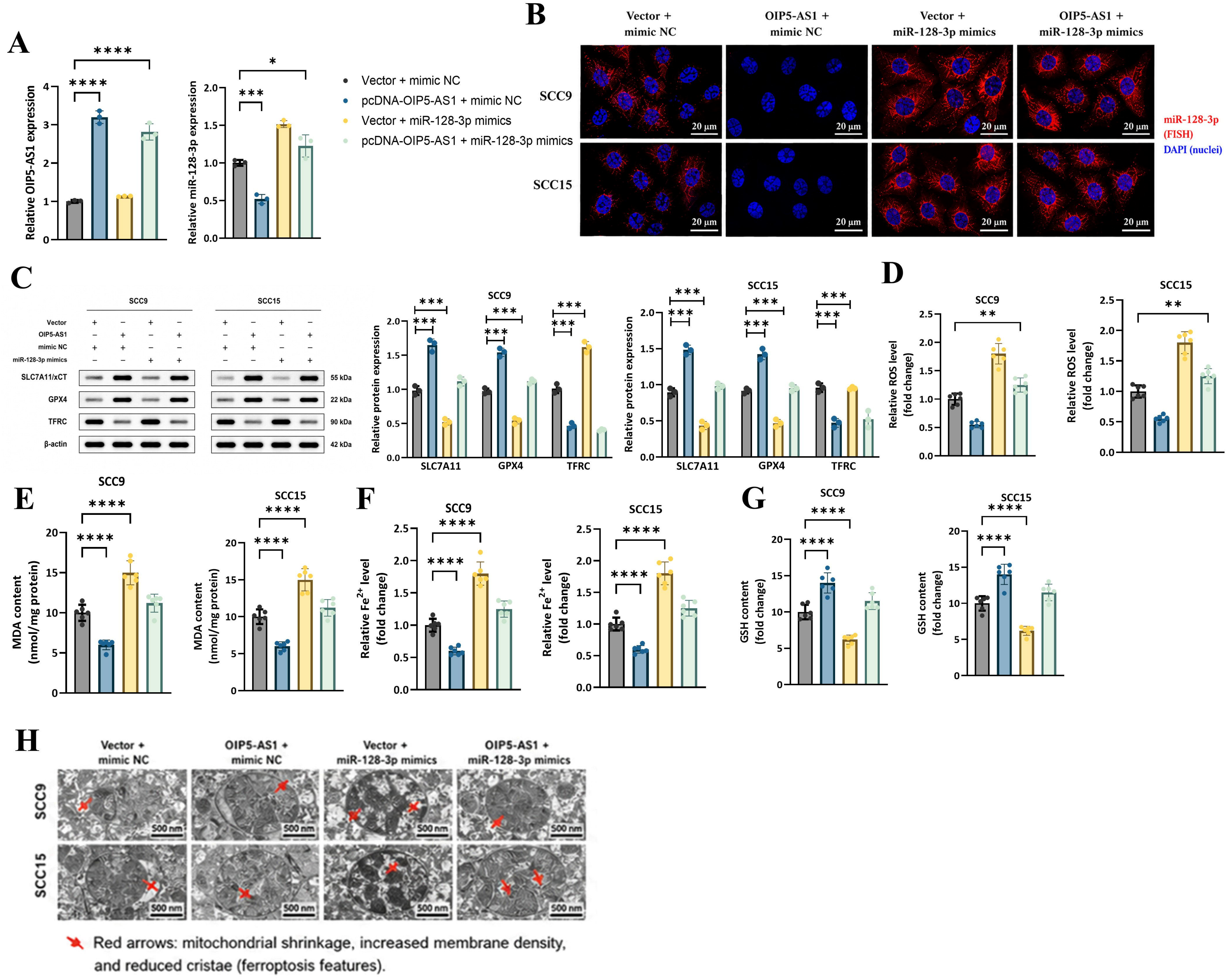
miR-128-3p reversed OIP5-AS1-mediated ferroptosis suppression in OSCC cells. (a) qRT-PCR analysis of OIP5-AS1 and miR-128-3p expression after co-transfection with pcDNA3.1-OIP5-AS1 and miR-128-3p mimics. (b) Representative RNA-FISH images showing intracellular localization and expression of miR-128-3p after rescue experiments in SCC9 and SCC15 cells. Red fluorescence indicates miR-128-3p, and blue fluorescence indicates DAPI-stained nuclei. (c) Western blot analysis and quantitative protein expression of SLC7A11/xCT, GPX4, and TFRC following rescue experiments. (d-g) Quantitative analysis of intracellular ROS levels, MDA content, Fe²⁺ levels, and GSH content after co-transfection with OIP5-AS1 and miR-128-3p mimics. (h) Representative transmission electron microscopy images showing ferroptosis-associated mitochondrial changes in rescue experiments. Red arrows indicate mitochondrial shrinkage, increased membrane density, and reduced cristae. Data are expressed as mean ± SD from three independent experiments. **p < 0.01, ***p < 0.001, ****p < 0.0001.

### 3.7 miR-128-3p attenuated OIP5-AS1-induced tumor growth and restored ferroptosis in OSCC xenografts

To determine whether the OIP5-AS1/miR-128-3p axis regulates OSCC progression *in vivo*, xenograft tumor models were established using OSCC cells with stable OIP5-AS1 overexpression. Mice were divided into three groups: OE-NC + agomir-control, OE-OIP5-AS1 + agomir-control, and OE-OIP5-AS1 + miR-128-3p agomir. OIP5-AS1 overexpression significantly promoted xenograft tumor growth, as evidenced by markedly increased tumor volume and tumor weight compared with the control group. Importantly, administration of miR-128-3p agomir significantly attenuated OIP5-AS1-induced tumor growth, resulting in reduced tumor volume and tumor weight relative to the OE-OIP5-AS1 + agomir-control group (**Figure 7A&B**). qRT-PCR analysis further confirmed that OIP5-AS1 expression remained elevated in tumors derived from OIP5-AS1-overexpressing cells, whereas miR-128-3p agomir treatment markedly restored miR-128-3p expression in xenograft tissues (**Figure 7C**). Western blot analysis demonstrated that OIP5-AS1 overexpression increased SLC7A11/xCT and GPX4 expression while decreasing TFRC expression *in vivo*. However, restoration of miR-128-3p partially reversed these alterations, reducing SLC7A11/xCT and GPX4 expression and increasing TFRC levels (**Figure 7D**). Consistently, ferroptosis-associated biochemical analyses showed that OIP5-AS1-overexpressing tumors exhibited decreased ROS accumulation, MDA production, and Fe²⁺ levels together with elevated GSH content, indicating suppression of ferroptosis. In contrast, miR-128-3p agomir treatment restored ferroptosis-related oxidative stress, as reflected by increased ROS, MDA, and Fe²⁺ levels and reduced GSH content (**Figure 7E–H**). Collectively, these findings demonstrate that miR-128-3p suppresses OIP5-AS1-driven OSCC tumor growth by restoring ferroptosis *in vivo*.

**Figure 7.**
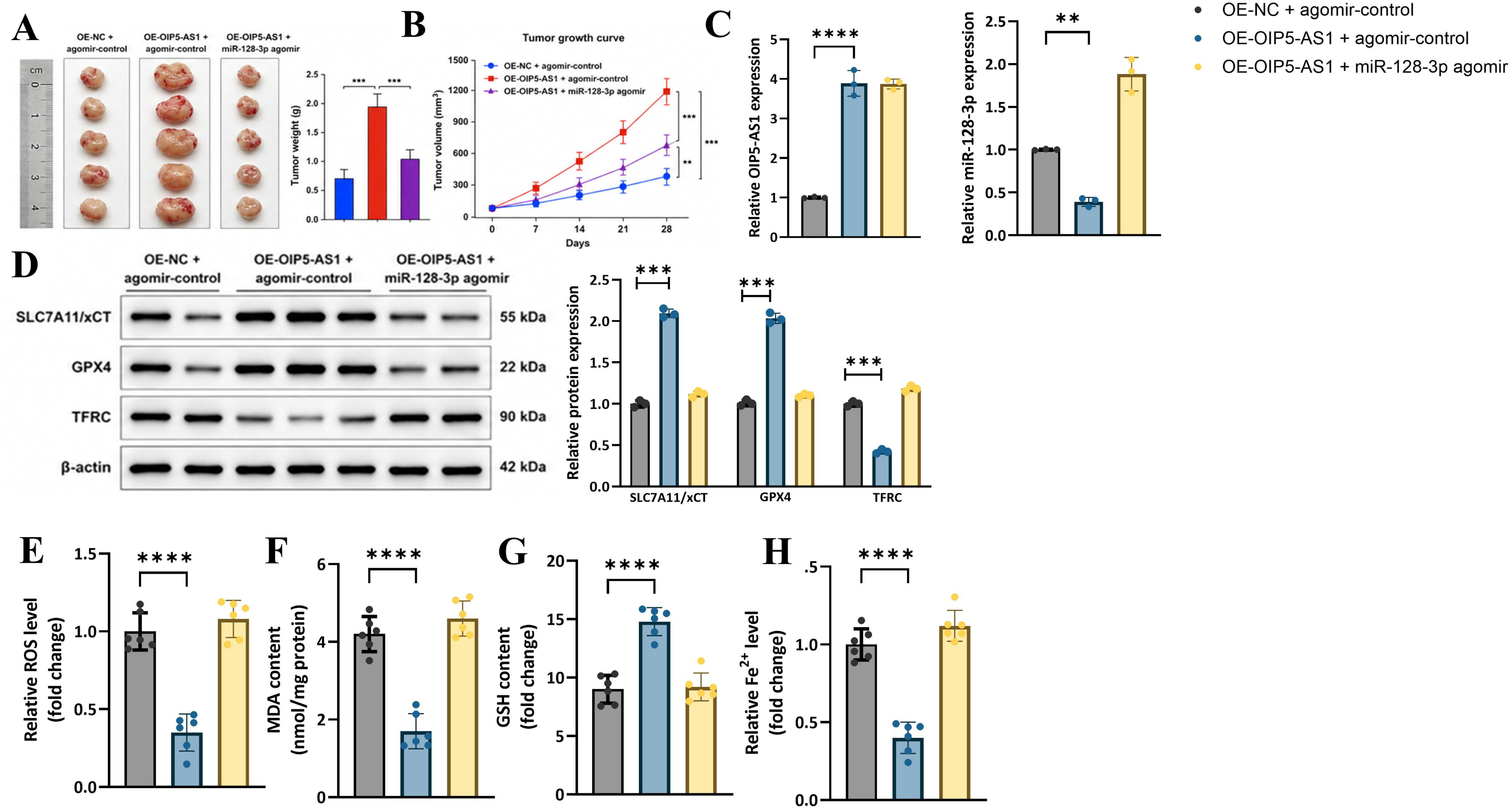
miR-128-3p attenuated OIP5-AS1-induced tumor growth and restored ferroptosis in OSCC xenografts. (a) Representative xenograft tumor images and quantitative tumor-weight analysis in nude mice from different treatment groups. (b) Tumor growth curves showing xenograft tumor volume changes during the experimental period. (c) qRT-PCR analysis of OIP5-AS1 and miR-128-3p expression in xenograft tumor tissues. (d) Western blot analysis and quantitative protein expression of SLC7A11/xCT, GPX4, and TFRC in xenograft tumors. (e-h) Quantitative analysis of intracellular ROS levels, MDA content, GSH content, and Fe²⁺ levels in xenograft tissues. Data are expressed as mean ± SD. **p < 0.01, ***p < 0.001, ****p < 0.0001.

### 3.8 OIP5-AS1 and miR-128-3p were dysregulated in cisplatin-resistant OSCC cells

To investigate whether the OIP5-AS1/miR-128-3p axis is associated with cisplatin resistance in OSCC, parental CAL-27 cells and cisplatin-resistant CAL-27/DDP cells were compared. qRT-PCR analysis demonstrated that OIP5-AS1 expression was significantly increased in CAL-27/DDP cells, whereas miR-128-3p expression was markedly decreased compared with parental CAL-27 cells (**Figure 8A&B**). Consistently, CCK-8 dose–response assays showed that CAL-27/DDP cells exhibited substantially reduced sensitivity to cisplatin treatment relative to CAL-27 cells (Figure 8C). IC₅₀ analysis further confirmed that the cisplatin-resistant CAL-27/DDP cells displayed a markedly higher IC₅₀ value than parental CAL-27 cells, with a resistance index of approximately 3.5-fold (**Figure 8D**). These findings suggest that upregulation of OIP5-AS1 and downregulation of miR-128-3p are closely associated with the acquisition of cisplatin resistance in OSCC cells. Based on these observations, a schematic model was proposed illustrating that OIP5-AS1 upregulation and miR-128-3p suppression may contribute to cisplatin resistance during the establishment of CAL-27/DDP cells (**Figure 8E**).

**Figure 8.**
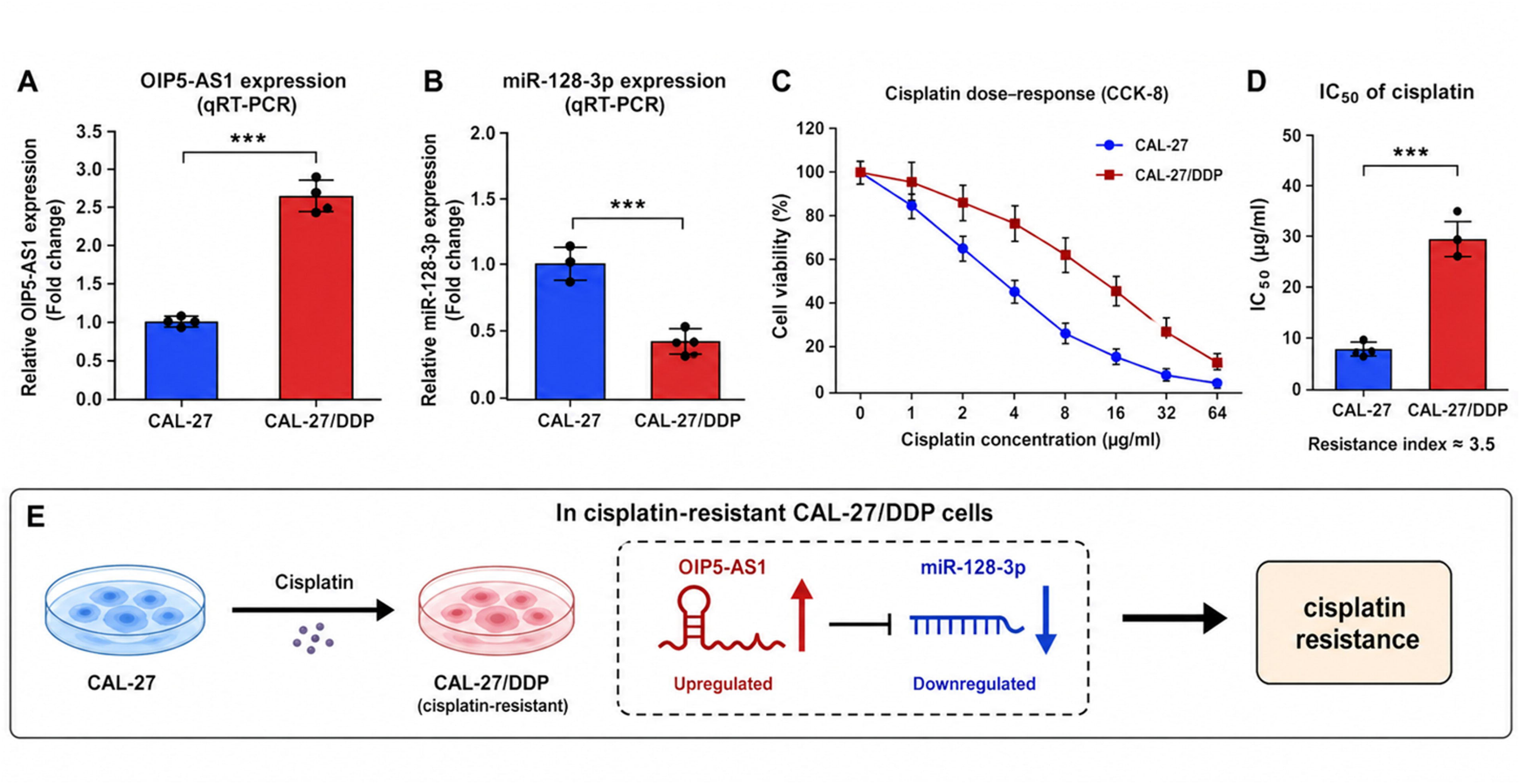
OIP5-AS1 and miR-128-3p were dysregulated in cisplatin-resistant OSCC cells. (a-b) qRT-PCR analysis of OIP5-AS1 and miR-128-3p expression in parental CAL-27 and cisplatin-resistant CAL-27/DDP cells. (c) CCK-8 dose–response curves showing cisplatin sensitivity in CAL-27 and CAL-27/DDP cells. (d) IC₅₀ analysis of cisplatin in CAL-27 and CAL-27/DDP cells. (e) Schematic illustration showing the dysregulated OIP5-AS1/miR-128-3p axis in cisplatin-resistant CAL-27/DDP cells. Data are expressed as mean ± SD from three independent experiments. ***p < 0.001.

### 3.9 OIP5-AS1 promoted cisplatin resistance by suppressing miR-128-3p-mediated ferroptosis

To investigate whether OIP5-AS1 regulates cisplatin resistance through miR-128-3p, rescue experiments were performed in cisplatin-resistant CAL-27/DDP cells by transfecting OIP5-AS1 overexpression plasmids alone or together with miR-128-3p mimics. Colony formation assays demonstrated that OIP5-AS1 overexpression significantly enhanced the colony-forming ability of CAL-27/DDP cells under cisplatin treatment, whereas restoration of miR-128-3p markedly attenuated this effect and reduced colony formation toward control levels (**Figure 9A**). Cell-cycle analysis further showed that OIP5-AS1 overexpression decreased the proportion of cells in the G0/G1 phase and increased the S-phase population, indicating enhanced cell-cycle progression under cisplatin exposure. In contrast, reintroduction of miR-128-3p partially reversed these alterations by increasing the G0/G1-phase population and reducing the S-phase fraction (**Figure 9B**). Consistently, flow-cytometric apoptosis analysis demonstrated that OIP5-AS1 overexpression significantly reduced cisplatin-induced apoptosis in CAL-27/DDP cells, whereas miR-128-3p mimics restored apoptotic cell death (**Figure 9C**). We next examined whether ferroptosis participated in this process. Western blot analysis revealed that OIP5-AS1 overexpression increased SLC7A11/xCT and GPX4 expression while decreasing TFRC expression in cisplatin-resistant cells. Restoration of miR-128-3p reversed these effects, resulting in reduced SLC7A11/xCT and GPX4 expression and elevated TFRC levels (**Figure 9D**). Moreover, ferroptosis-associated biochemical assays showed that OIP5-AS1 overexpression reduced intracellular ROS accumulation, MDA production, and Fe²⁺ levels while increasing GSH content, indicating suppression of ferroptosis. In contrast, miR-128-3p restoration markedly increased ROS, MDA, and Fe²⁺ accumulation and decreased intracellular GSH levels (**Figure 9E–H**). Collectively, these findings indicate that OIP5-AS1 promotes cisplatin resistance in OSCC cells by suppressing miR-128-3p-mediated ferroptosis, whereas restoration of miR-128-3p re-sensitizes cisplatin-resistant OSCC cells by inhibiting the SLC7A11/xCT–GPX4 axis and promoting ferroptotic cell death.

**Figure 9.**
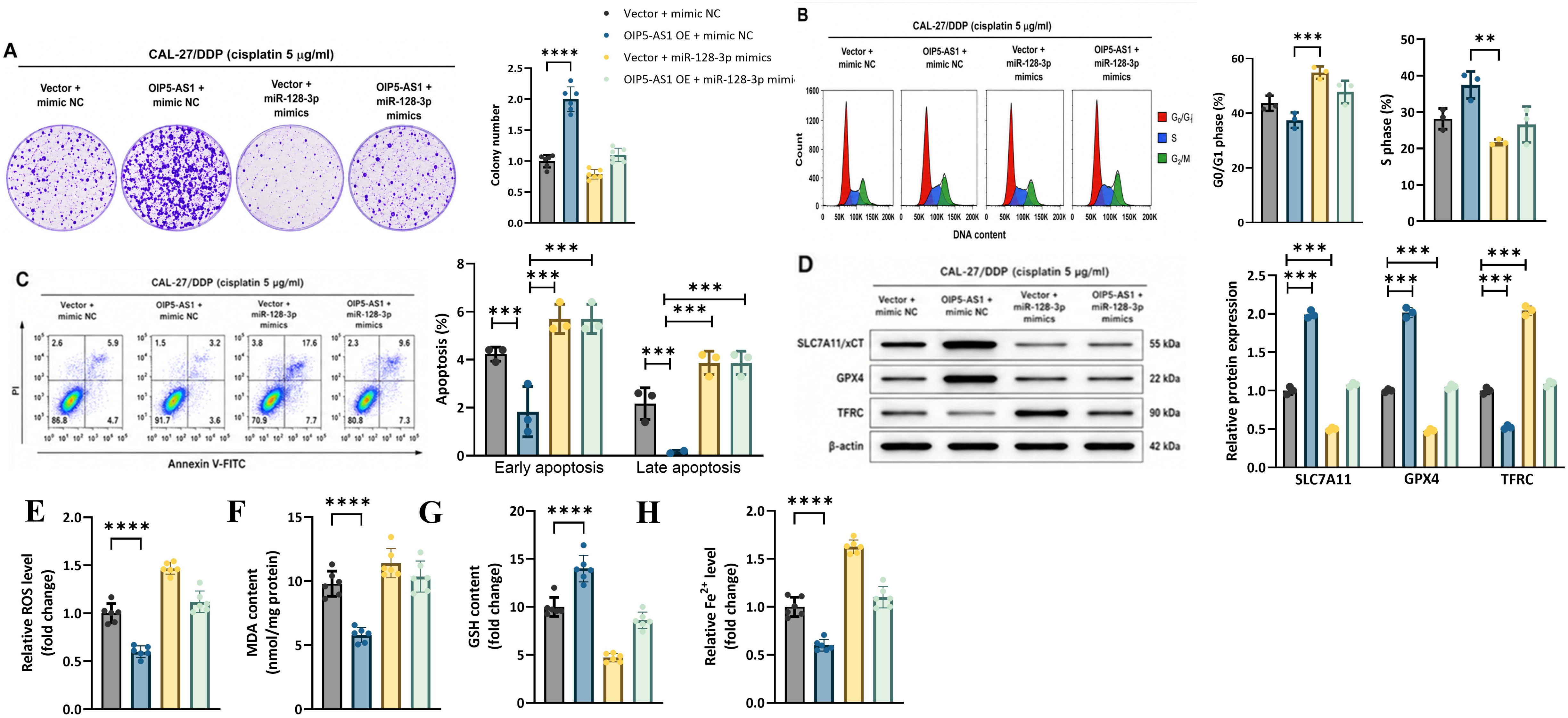
OIP5-AS1 promoted cisplatin resistance by suppressing miR-128-3p-mediated ferroptosis. (a) Representative colony formation images and quantitative analysis showing the effects of OIP5-AS1 and miR-128-3p on clonogenic survival of CAL-27/DDP cells under cisplatin treatment. (b) Representative flow-cytometric histograms and quantitative analysis of cell-cycle distribution in CAL-27/DDP cells following rescue experiments. (c) Representative Annexin V-FITC/PI flow-cytometric plots and quantitative apoptosis analysis after OIP5-AS1 overexpression and miR-128-3p restoration. (d) Western blot analysis and quantitative protein expression of SLC7A11/xCT, GPX4, and TFRC in CAL-27/DDP cells. (e-h) Quantitative analysis of intracellular ROS levels, MDA content, GSH content, and Fe²⁺ levels following rescue experiments. Data are expressed as mean ± SD from three independent experiments. **p < 0.01, ***p < 0.001, ****p < 0.0001.

## 4. Discussion

In the present study, we identified a previously uncharacterized ferroptosis-related regulatory mechanism by which OIP5-AS1 promotes OSCC progression and cisplatin resistance. Our data showed that OIP5-AS1 was markedly upregulated in OSCC tissues and cells, whereas miR-128-3p was significantly downregulated. High OIP5-AS1 expression was associated with aggressive clinicopathological characteristics, including advanced clinical stage, lymph-node metastasis, and distant metastasis. Functionally, OIP5-AS1 enhanced OSCC cell proliferation, colony formation, migration, invasion, cell-cycle progression, and EMT, while reducing apoptosis. Mechanistically, OIP5-AS1 acted as a molecular sponge for miR-128-3p, thereby relieving miR-128-3p-mediated repression of SLC7A11/xCT. Activation of the SLC7A11/xCT-GPX4 antioxidant defense axis suppressed iron-dependent lipid peroxidation and ferroptosis. Importantly, restoration of miR-128-3p reversed the pro-tumorigenic and anti-ferroptotic effects of OIP5-AS1 both *in vitro* and *in vivo*. Furthermore, OIP5-AS1 was increased in cisplatin-resistant OSCC cells, and miR-128-3p restoration re-sensitized resistant cells to cisplatin by promoting ferroptosis. These findings suggest that the OIP5-AS1/miR-128-3p/SLC7A11 axis represents a critical mechanism of ferroptosis evasion in OSCC.

LncRNAs are increasingly recognized as important regulators of OSCC progression and therapeutic response[35]. OIP5-AS1 has been implicated in several malignant phenotypes, including proliferation, migration, invasion, EMT, and chemoresistance. In OSCC, previous work showed that OIP5-AS1 was upregulated in cisplatin-resistant cells and that OIP5-AS1 knockdown enhanced cisplatin sensitivity through the miR-27b-3p/TRIM14 axis[36]. Our findings are consistent with the oncogenic role of OIP5-AS1 in OSCC chemoresistance but extend the current understanding in two important ways. First, we demonstrate that OIP5-AS1 is not only involved in cisplatin resistance but also contributes to basal OSCC malignant progression. We also provide evidence that OIP5-AS1 promotes OSCC progression through ferroptosis suppression, rather than only through classical proliferation- or apoptosis-related pathways. Therefore, OIP5-AS1 may function as a broader regulatory hub linking non-coding RNA dysregulation, redox homeostasis, ferroptosis evasion, and chemoresistance in OSCC.

The inverse expression pattern between OIP5-AS1 and miR-128-3p in OSCC tissues and cells suggested a potential regulatory relationship. Our OIP5-AS1 gain- and loss-of-function experiments further showed that OIP5-AS1 negatively regulated miR-128-3p expression. The dual-luciferase reporter assay confirmed that miR-128-3p directly interacted with the predicted binding region of OIP5-AS1. These results support a competing endogenous RNA model in which OIP5-AS1 sequesters miR-128-3p and reduces its downstream tumor-suppressive activity. miR-128-3p has been reported to exert tumor-suppressive effects in several cancers. In tongue squamous cell carcinoma, miR-128-3p was shown to suppress tumor growth and enhance cisplatin sensitivity by targeting MAP2K7[19]. Our study further expands the functional spectrum of miR-128-3p in oral malignancies by demonstrating that miR-128-3p can promote ferroptosis through direct repression of SLC7A11/xCT.

Ferroptosis is characterized by iron-dependent lipid peroxidation and failure of cellular antioxidant defense. Among the major anti-ferroptotic systems, the SLC7A11/xCT-GSH-GPX4 pathway plays a central role. SLC7A11/xCT imports cystine into cells, supports glutathione synthesis, and thereby maintains GPX4-mediated detoxification of lipid hydroperoxides[37]. Upregulation of this pathway protects cancer cells from ferroptosis and may contribute to tumor progression and treatment resistance. In the present study, OSCC tissues showed increased SLC7A11/xCT and GPX4 expression and reduced TFRC expression compared with adjacent normal tissues, suggesting that ferroptosis may be suppressed during OSCC development. Consistently, OIP5-AS1 overexpression increased SLC7A11/xCT and GPX4, reduced TFRC, decreased ROS, MDA, and Fe²⁺ accumulation, and increased GSH levels. In contrast, OIP5-AS1 knockdown produced the opposite effects and induced mitochondrial changes compatible with ferroptosis. These results indicate that OIP5-AS1 protects OSCC cells from ferroptotic injury by strengthening the SLC7A11/xCT-GPX4 axis and limiting iron-dependent oxidative stress.

A key mechanistic finding of this study is that miR-128-3p directly targets SLC7A11. Bioinformatic analysis identified predicted miR-128-3p binding sites within the SLC7A11 3′UTR, and dual-luciferase assays confirmed the direct interaction. Functionally, miR-128-3p overexpression reduced SLC7A11/xCT and GPX4 expression, increased TFRC expression, and promoted ferroptosis-related changes, including increased ROS, MDA, and Fe²⁺ levels and decreased GSH content[38, 39]. Conversely, the inhibition of miR-128-3p enhanced the anti-ferroptotic SLC7A11/xCT-GPX4 pathway. These observations are consistent with previous evidence from prostate cancer showing that OIP5-AS1 promotes ferroptosis resistance through miR-128-3p/SLC7A11 signaling. However, our study demonstrates this regulatory axis in OSCC and links it directly to both malignant progression and cisplatin resistance.

The rescue experiments further support the functional importance of miR-128-3p in OIP5-AS1-mediated ferroptosis suppression. OIP5-AS1 overexpression increased SLC7A11/xCT and GPX4 expression and attenuated ferroptosis-related oxidative injury, whereas co-transfection with miR-128-3p mimics partially reversed these effects. The fact that miR-128-3p restoration restored ferroptosis despite continued OIP5-AS1 overexpression suggests that miR-128-3p is a major downstream mediator of OIP5-AS1. In vivo, OIP5-AS1 overexpression accelerated xenograft tumor growth, while miR-128-3p agomir administration reduced tumor volume and tumor weight and restored ferroptosis-related molecular changes. These findings indicate that the OIP5-AS1/miR-128-3p/SLC7A11 axis is not limited to cultured cells but also contributes to OSCC tumor growth in vivo.

The relationship between ferroptosis and OSCC has attracted increasing attention. Recent reviews and experimental studies have highlighted the importance of the SLC7A11-GSH-GPX4 axis in OSCC ferroptosis regulation. For example, the PER1/HIF-1α feedback loop has been reported to promote ferroptosis and inhibit OSCC progression, with PER1 negatively correlated with GPX4 and HIF-1α expression in OSCC tissues[40]. Our findings add another layer to this field by identifying a non-coding RNA-mediated mechanism upstream of SLC7A11/xCT. Specifically, OIP5-AS1 functions as an anti-ferroptotic lncRNA, whereas miR-128-3p acts as a pro-ferroptotic miRNA in OSCC. This regulatory model provides a mechanistic explanation for why OSCC cells with high OIP5-AS1 expressions may exhibit enhanced survival, invasion, and tumor-forming capacity.

Another important aspect of this study is the connection between ferroptosis evasion and cisplatin resistance. Cisplatin remains one of the most used chemotherapeutic agents for OSCC, but acquired resistance markedly limits its clinical efficacy. In our study, cisplatin-resistant CAL-27/DDP cells displayed increased OIP5-AS1 and reduced miR-128-3p expression compared with parental CAL-27 cells. OIP5-AS1 overexpression enhanced colony formation and cell-cycle progression under cisplatin treatment, reduced apoptosis, and suppressed ferroptosis-related oxidative stress. In contrast, miR-128-3p restoration largely reversed these effects and re-sensitized resistant cells to cisplatin. These findings suggest that OIP5-AS1-mediated ferroptosis evasion is an important contributor to cisplatin resistance in OSCC. This conclusion is also supported by previous evidence that ferroptosis induction can enhance cisplatin responsiveness in OSCC cells; for example, carnosic acid was reported to re-sensitize cisplatin-resistant OSCC cells by inducing ferroptosis through inhibition of the Nrf2/HO-1/xCT pathway.

The present study has potential translational implications. OIP5-AS1 may serve as a biomarker for OSCC aggressiveness and cisplatin resistance, particularly because its high expression was associated with advanced stage and metastatic features. Moreover, targeting OIP5-AS1 may restore miR-128-3p activity, suppress SLC7A11/xCT-GPX4 signaling, and increase ferroptotic vulnerability. In addition, therapeutic delivery of miR-128-3p mimics or agomirs may represent a potential strategy to overcome OIP5-AS1-driven tumor growth and drug resistance. Finally, the combination of cisplatin with ferroptosis-promoting approaches may improve therapeutic efficacy in OIP5-AS1-high OSCC. These possibilities support further development of RNA-based and ferroptosis-based therapeutic strategies for OSCC.

Several limitations should be acknowledged. Although clinical tissue analysis showed a significant association between OIP5-AS1 expression and aggressive clinicopathological features, larger multicenter cohorts with long-term follow-up are needed to evaluate whether OIP5-AS1 can independently predict overall survival, disease-free survival, or response to platinum-based therapy. The current mechanism focuses on the OIP5-AS1/miR-128-3p/SLC7A11 axis, but OIP5-AS1 may regulate additional miRNAs or downstream targets. Likewise, miR-128-3p may control other ferroptosis- or chemoresistance-related genes besides SLC7A11. Additionally, although luciferase assays support direct regulatory interactions, RNA immunoprecipitation, biotin-labeled RNA pull-down, or AGO2-RIP experiments would further strengthen the ceRNA mechanism. Fourth, ferroptosis specificity should be further validated using ferroptosis inhibitors such as ferrostatin-1, liproxstatin-1, or deferoxamine, as well as lipid ROS detection using C11-BODIPY. Fifth, cisplatin resistance should ideally be confirmed in additional resistant OSCC cell lines, patient-derived organoids, and orthotopic OSCC models to better recapitulate the tumor microenvironment.

## 5. Conclusion

Our study demonstrates that OIP5-AS1 promotes OSCC progression and cisplatin resistance by suppressing miR-128-3p-mediated ferroptosis. Mechanistically, OIP5-AS1 sponges miR-128-3p, thereby increasing SLC7A11/xCT expression, activating the GPX4 antioxidant defense pathway, reducing iron-dependent lipid peroxidation, and protecting OSCC cells from ferroptotic death. Restoration of miR-128-3p reverses OIP5-AS1-induced ferroptosis evasion, inhibits tumor growth, and restores cisplatin sensitivity. These findings reveal a novel OIP5-AS1/miR-128-3p/SLC7A11 regulatory axis and suggest that targeting ferroptosis evasion may provide a promising therapeutic strategy for OSCC.

## CRediT authorship contribution statement

**Hongyan Gao** contributed to conceptualization, methodology, investigation, data curation, formal analysis, and writing of the original draft. **Jijun Chen** participated in investigation, validation, and formal analysis. **Yuyuan Shi** contributed to data curation, visualization, and software analysis. **Keda Fang** participated in methodology and investigation. **Danhua Ma** contributed to validation and resources. **Jiayan Fan** participated in formal analysis and visualization. **Xinyu Xia** contributed to investigation and data curation. **Haokun Chen** participated in methodology and validation. **Liang Wang** contributed to conceptualization, supervision, funding acquisition, project administration, and manuscript review and editing.

